# Species and Orientation Recognition of Bark and Ambrosia Beetles from Standardized Images Using Deep Learning

**DOI:** 10.64898/2026.12.23.776326

**Authors:** Hossein Shirali, Nils Beyer, Andrea Battisti, Manuela Branco, Tim Burzlaff, Valerio Caruso, Massimo Faccoli, Jörg Müller, Davide Rassati, Alain Roques, Markus Reischl, Peter H. W. Biedermann, Christian Pylatiuk

## Abstract

Bark and ambrosia beetles (Coleoptera: Curculionidae: Scolytinae) are major agents of forest disturbance, and reliable species identification is increasingly important for surveillance, outbreak management, and early detection of non-native taxa. Manual morphological identification is expert-dependent, whereas molecular approaches require laboratory workflows that are often impractical for routine screening. We evaluated whether standardized Entomoscope imaging combined with deep learning can support two laboratory tasks: fine-grained scolytine species classification and specimen-orientation recognition. The dataset comprised 17 scolytine taxa (16 from nine genera, plus one pooled class), including five species non-native to Europe, and three negative-control categories for non-target images. We benchmarked convolutional and transformer-based architectures across four preprocessing variants, optimized the best-performing species classifier, assessed stability across five specimen-grouped data partitions and on a temporal holdout, and generated attention-rollout visualizations. The optimized species classifier achieved 98.57% weighted F1-score on the held-out test set (98.60% mean across the five partition models), while the orientation model achieved 98.11% test weighted F1-score. Preprocessing experiments, interpretability visualizations, and a preliminary external test indicated that specimen morphology provided substantial predictive signal, but setup-specific acquisition context also contributed: on new images from one of the two imaging setups, accuracy was high only for taxa whose training images came from that setup. These results demonstrate a laboratory-validated, non-destructive triage method for smart forest-pest monitoring and phytosanitary screening of non-native scolytines, provided that images are acquired under a standardized protocol, including the same lens magnification; deployment beyond the imaging setups represented in training requires multi-setup training data and external validation.

## 1. Introduction

Bark and ambrosia beetles (Coleoptera: Curculionidae: Scolytinae; hereafter scolytines) are among the most important insect groups affecting forest health worldwide. Outbreaks of native species such as the European spruce bark beetle, *Ips typographus*, have affected large areas of European forests under climate-related stress [1]. In addition, global trade and climate change have increased the number of alien scolytine species arriving in new regions [2–4]. More than 120 bark and ambrosia beetle species are known worldwide to be established outside their native range [2,3,5–7]. Under the EU plant-health framework established by Regulation (EU) 2016/2031, Commission Implementing Regulation (EU) 2019/2072 collectively lists non-EU Scolytinae under the Union quarantine-pest entry “Scolytinae spp. (non-European)” [8,9]. A 2024 pest categorization by the European Food Safety Authority reviewed 6,495 scolytine species worldwide, retained 88 non-EU species on non-coniferous hosts as candidates for Union quarantine pest status, and concluded that reliable identification methods are lacking for many; 20 of the 88 cannot currently be identified reliably [10]. These regulatory and surveillance demands increase the need for rapid, repeatable, and taxonomically reliable identification workflows.

Species identification remains a practical bottleneck. Morphological identification of scolytine beetles depends on small diagnostic characters and requires taxonomic expertise, suitable microscopy, and careful specimen handling [11,12]. Molecular approaches can provide reliable identification for selected targets, but they require laboratory infrastructure, consumables, and additional processing steps [13]. For many screening tasks, an image-based system that preserves the specimen and provides a fast and preliminary identification would be valuable, especially if it can operate on standardized images generated as part of routine digitization. Online identification resources, ranging from expert-built keys and taxonomic web resources for scolytines [12] to automated image-recognition tools [14,15], provide valuable support for insect identification, but the applicability of automated tools depends on the taxonomic groups and image types represented in their training datasets. The present study therefore focused on developing a task-specific classifier for a defined set of bark and ambrosia beetle species using standardized Entomoscope images, to complement these resources.

Deep learning has already shown strong potential for insect image classification, including agricultural and forest insects [16–20]. Recent Coleoptera-focused studies make this potential more directly relevant to forest surveillance. Marais et al. [15] reported near-perfect genus-level bark beetle classification using a MaxViT-based approach on multi-specimen composite images, and Entomoscope-based deep learning has also been applied to *Agrilus* jewel beetle surveillance [21]. These studies show that deep learning can support Coleoptera identification, but species-level scolytine classification from standardized, specimen-level laboratory images remains insufficiently evaluated. The challenge is fine-grained: many target species are small and morphologically similar, and besides overall body shape, identification often relies on the number and size of small spines, hairs, or invaginations, particularly on the head and elytra [11,12]. Because each specimen is imaged in several orientations, random image-level splits can place views of the same individual in both training and test sets and inflate accuracy. Standardized acquisition can also introduce background cues that a model may exploit instead of diagnostic morphology. For applied entomology, it therefore matters under which imaging and preprocessing conditions a model achieves high accuracy.

Standardized imaging platforms make this question testable. The Entomoscope provides controlled photomicroscopy for insect digitization [22], and the ENIMAS workflow extends this concept with automated preprocessing, including cropping and background standardization [23]. Standardized specimen images have also supported automated triage tasks such as orientation recognition, sex identification, and anatomical segmentation [24]. For scolytine classification, standardization also provides a reproducible setting in which the effects of cropping and background replacement can be evaluated directly. Comparing original, cropped, and background-standardized image versions tests whether predictive performance is retained when the controlled imaging context is reduced.

Here, we evaluate a controlled, specimen-level deep learning pipeline for automated scolytine classification using standardized Entomoscope images. Our contributions are threefold: (i) a systematic benchmark of nine modern convolutional and transformer-based architectures for fine-grained species identification; (ii) an orientation classifier to support automated specimen sorting; and (iii) a critical evaluation of dataset preprocessing, attention-rollout visualizations, and a preliminary external test on newly acquired images to assess how model performance depends on diagnostic specimen morphology and controlled image context. We evaluate the system as a laboratory-validated triage method that could be integrated into smart forest-pest monitoring workflows.

## 2. Materials and methods

### 2.1. Specimen collection, imaging, and dataset

Scolytine specimens originated from trap collections in Germany, France, and Italy and were identified by expert taxonomists to species level (*Xyleborinus* to genus only). Additional non-target specimens of other beetle families (Coleoptera) and other insect orders were included as negative-control classes, and all specimens were preserved in 80% ethanol.

Specimens were imaged using the Entomoscope standardized photomicroscopy platform, including the original Entomoscope [22] and, for images acquired after the hardware and software update, Entomoscope 2.0 [23]. Both systems capture multiple focal planes per specimen, which were combined into a single extended-depth-of-field image using the focus-stacking software Helicon Focus 8 [25]. Each specimen was photographed in up to four orientations—dorsal, ventral, left lateral, and right lateral—yielding multiple images per individual. All images were acquired under the same standardized protocol at two sites, the Karlsruhe Institute of Technology (KIT) and the University of Padua (hereafter the two imaging setups), whose image backgrounds differed in color. Four taxa (*Ips amitinus*, *I. cembrae*, *I. sexdentatus*, and *Gnathotrichus materiarius*) were imaged entirely or mainly at Padua, and nearly all images of the other taxa at KIT.

The resulting dataset comprised 5,641 images assigned to 20 classes, where class denotes a machine-learning prediction label rather than a Linnaean taxonomic rank. These comprised 17 scolytine target taxa (15 named species, one genus-level *Xyleborinus* spp. class, and one pooled “Other bark beetles” class for sparsely represented scolytine taxa; its composition is given in Table 1) and three negative-control classes (“Other beetles,” “Other insects,” and “Background”; Table 1). Excluding the pooled class, the scolytine taxa represent nine genera: four genera of phloem-feeding bark beetles (*Hylurgus*, *Ips*, *Pityogenes*, and *Pityokteines*) and five genera of fungus-farming ambrosia beetles (*Amasa*, *Gnathotrichus*, *Xyleborinus*, *Xyleborus*, and *Xylosandrus*). Five of the named species are non-native to Europe: *Amasa parviseta*, *Gnathotrichus materiarius*, *Xylosandrus compactus*, *X. crassiusculus*, and *X. germanus* (Table 1) [2,26–29]. *Amasa parviseta*, *Xylosandrus compactus*, *X. crassiusculus*, and *X. germanus* were represented only by females, because males of these species are rare and minute [30], whereas *Xyleborus monographus* was represented mainly by males, as available in the collections. The dataset showed moderate class imbalance, with the largest class (*Ips typographus*, n = 863) containing approximately eight times as many images as the smallest class (Background, n = 107). This imbalance was addressed through focal loss and class weighting during training (Section 2.5). The image dataset is available on Zenodo [31].

**Table 1.**
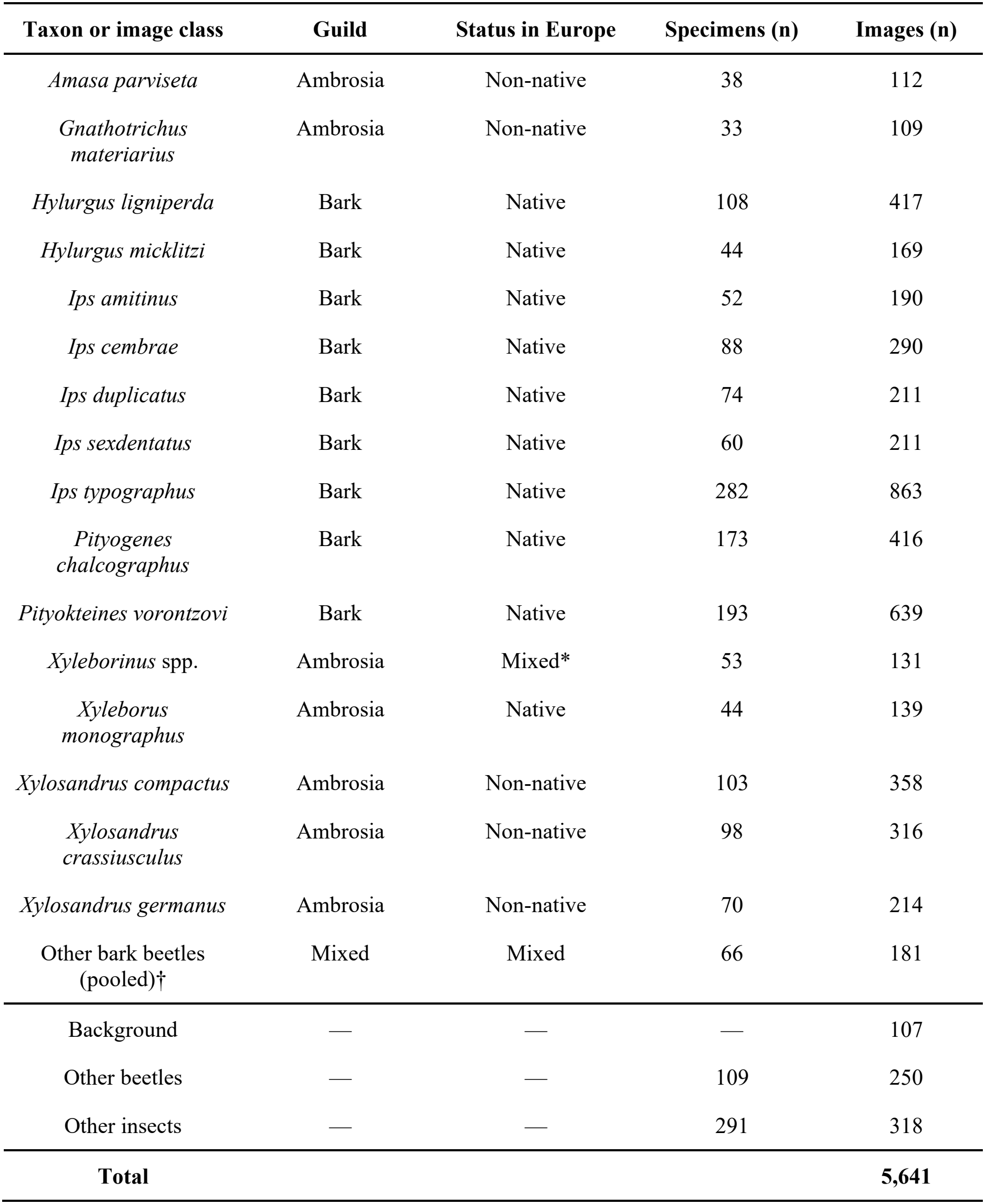
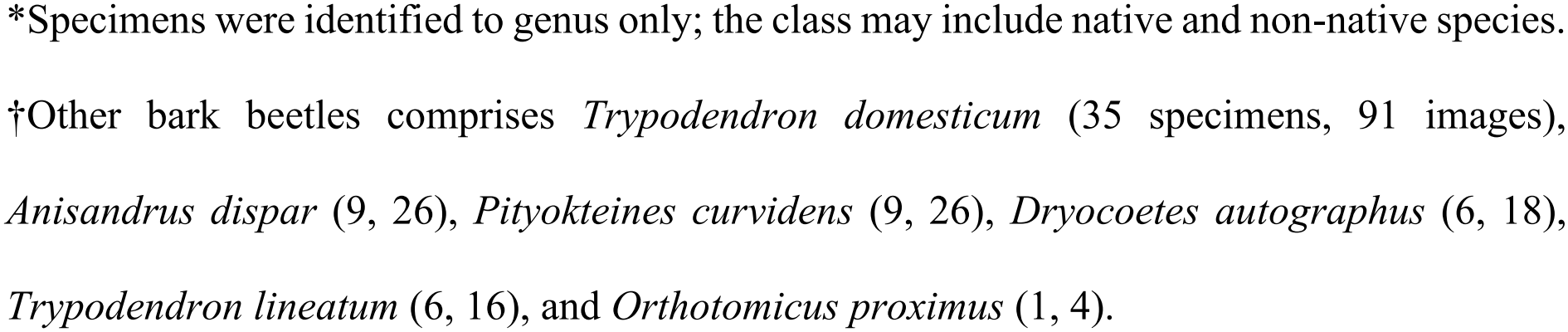
Dataset composition (verified labels; Section 2.3): 17 scolytine taxa and three negative-control classes. Guild: bark beetles feed in phloem; ambrosia beetles cultivate fungi in xylem galleries. Status refers to Europe [2,26–29]. Specimens are unique individuals, each imaged in up to four orientations. —, not applicable.

| **Taxon or image class** | **Guild** | **Status in Europe** | **Specimens (n)** | **Images (n)** |
|---|---|---|---|---|
| *Amasa parviseta* | Ambrosia | Non-native | 38 | 112 |
| *Gnathotrichus materiarius* | Ambrosia | Non-native | 33 | 109 |
| *Hylurgus ligniperda* | Bark | Native | 108 | 417 |
| *Hylurgus micklitzi* | Bark | Native | 44 | 169 |
| *Ips amitinus* | Bark | Native | 52 | 190 |
| *Ips cembrae* | Bark | Native | 88 | 290 |
| *Ips duplicatus* | Bark | Native | 74 | 211 |
| *Ips sexdentatus* | Bark | Native | 60 | 211 |
| *Ips typographus* | Bark | Native | 282 | 863 |
| *Pityogenes chalcographus* | Bark | Native | 173 | 416 |
| *Pityokteines vorontzovi* | Bark | Native | 193 | 639 |
| *Xyleborinus* spp. | Ambrosia | Mixed* | 53 | 131 |
| *Xyleborus monographus* | Ambrosia | Native | 44 | 139 |
| *Xylosandrus compactus* | Ambrosia | Non-native | 103 | 358 |
| *Xylosandrus crassiusculus* | Ambrosia | Non-native | 98 | 316 |
| *Xylosandrus germanus* | Ambrosia | Non-native | 70 | 214 |
| Other bark beetles (pooled)† | Mixed | Mixed | 66 | 181 |
| Background | — | — | — | 107 |
| Other beetles | — | — | 109 | 250 |
| Other insects | — | — | 291 | 318 |
| **Total** |  |  |  | **5,641** |

\*Specimens were identified to genus only; the class may include native and non-native species.
†Other bark beetles comprises *Trypodendron domesticum* (35 specimens, 91 images), *Anisandrus dispar* (9, 26), *Pityokteines curvidens* (9, 26), *Dryocoetes autographus* (6, 18), *Trypodendron lineatum* (6, 16), and *Orthotomicus proximus* (1, 4).

### 2.2. Dataset preprocessing and versioning

To investigate the effect of image preprocessing on classification performance, four dataset versions were created from the same raw images using the ENIMAS data-processing workflow [23] (Fig. 1):

**V1 (Original):** Entomoscope images without modification. Specimens appear on the original imaging substrate.

**V2 (Cropped):** Specimens were cropped to a tight bounding box using the YOLO-based cropping module in ENIMAS, which localizes insect regions of interest (ROIs) [32]. This removed most of the background while retaining the full specimen.

**V3 (Uniform background):** The specimen foreground was segmented from the background using the BoxSegmenter/Finegrain segmentation workflow implemented in ENIMAS [33], and placed onto a uniform gray background. This preserved the original image scale but standardized the background.

**V4 (Cropped + uniform background):** A combination of V2 and V3: specimens were first segmented from the background, placed on a uniform gray background, and then cropped to a tight bounding box.

These versions tested whether classification performance was retained when the acquisition context of the original images was reduced.

**Fig. 1.**
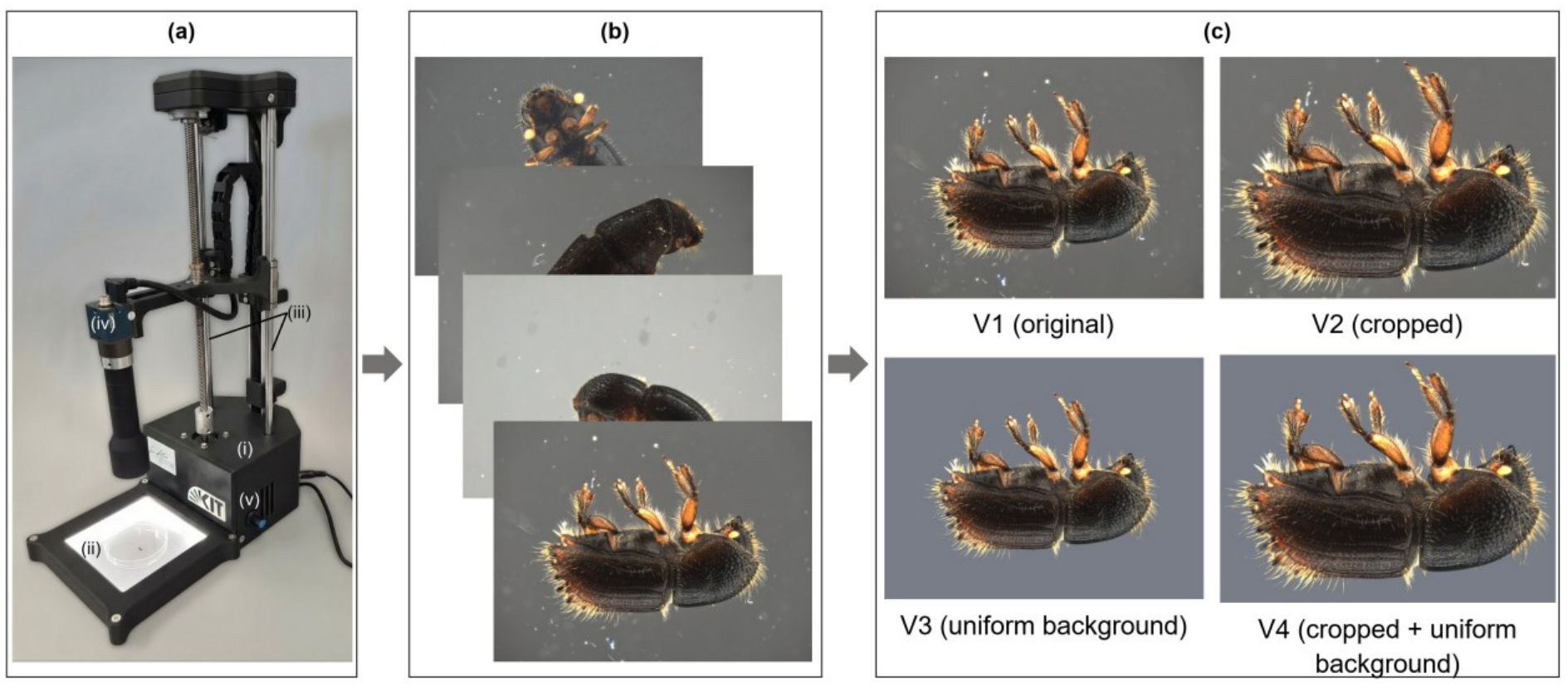
(a) Controlled image acquisition with the Entomoscope platform followed by ENIMAS-based preprocessing. (b) Representative images for selected scolytine species. (c) Illustration of the four dataset preprocessing variants applied to the same *Ips typographus* specimen: V1 (original), V2 (cropped), V3 (uniform background), and V4 (cropped + uniform background).

### 2.3. Data splitting strategy

For species classification, data were split into training (70%), validation (15%), and test (15%) subsets using a stratified strategy with specimen identifiers as grouping variables. All images of a given specimen were assigned exclusively to one subset to prevent the same individual from contributing images to both model training and model evaluation.

The test set was archived and held out from all model development decisions, while the validation set was used for early stopping and hyperparameter and model selection.

As an additional robustness check, a separate BEiT V2 model was trained with the Optuna-selected hyperparameters on a temporal split. Within each of the 17 scolytine taxa, specimens were ordered by image acquisition sequence and divided chronologically at the specimen level into training (earliest ∼70%), validation (∼15%), and test (most recent ∼15%) subsets. Negative-control images were used for training only; the temporal validation and test subsets therefore contained only scolytine taxa.

All specimens had been identified by expert taxonomists before imaging (Section 2.1); after model training, all images were additionally re-examined by expert taxonomists as a final quality-control step. The review affected 11 images (0.2% of the dataset): 10 labels were corrected and one spider image was removed. Eight of the relabeled images belonged to two specimens that had been placed in the wrong image series during imaging: a female *Xyleborus monographus* photographed within the *Gnathotrichus materiarius* series and an *Orthotomicus proximus* (pooled “Other bark beetles” class) photographed within the *Hylurgus micklitzi* series; the other two were moved from “Other beetles” to “Other insects.” None of these images was in the training split of the main species model (five were in the validation and six in the test split), and split membership was otherwise unchanged. Because training had been completed, the models were not retrained. All model-selection steps (architecture benchmark, Optuna optimization, and early stopping; Sections 2.4 and 2.5) used the original labels, and the five-fold models (Section 2.6) were trained on the original development pool, which contained five of these images. All final evaluation scores (Section 3.2; Tables 2, S1, and S2) were obtained by rescoring the saved predictions against the verified labels; the benchmark scores in Fig. 2 therefore refer to the original validation labels.

### 2.4. Deep learning architectures

Nine deep learning architectures were benchmarked for species classification, covering both convolutional neural networks (CNNs) and vision transformers (ViTs). CNNs learn local visual patterns efficiently, whereas ViTs model relationships among image regions through attention mechanisms [34]. The benchmark included five YOLO11-cls model sizes (nano, small, medium, large, and extra-large) from the Ultralytics YOLO11 classification family [32]; BEiT V2, a vision transformer pretrained with masked image modeling [35]; ConvNeXt XLarge, a modernized pure-convolutional architecture [36]; EVA02, a pretrained vision transformer architecture [37]; and EfficientNetV2, an efficient CNN family designed for strong accuracy with reduced computational cost [38].

All models were initialized from publicly available ImageNet-pretrained weights and fine-tuned on the scolytine dataset. The YOLO11-cls models were obtained from Ultralytics [32], and BEiT V2-Large/16 (≈303 M parameters), ConvNeXt XLarge, EVA02, and EfficientNetV2-L were obtained from the Keras library keras_cv_attention_models [39]. This selection enabled a broad comparison of model families, model sizes, and pretraining strategies for fine-grained image classification.

In addition to species classification, a separate orientation classification task (dorsal, ventral, left lateral, right lateral) was addressed using YOLOv8x-cls [40] and YOLO11x-cls [32]. These CNN-based architectures were selected based on findings from a prior study on Phoridae (Diptera), in which a comparative analysis of multiple deep learning architectures showed that CNNs outperformed vision transformers for orientation classification [24]. The orientation annotation set comprised 4,947 scolytine images representing 1,573 unique specimens. Background, other beetle, and other insect images were excluded. These images were split at the image level, stratified by orientation, into training (70%; n = 3,463), validation (15%; n = 743), and test (15%; n = 741) subsets. The highest-probability orientation was used as the single predicted class for all reported metrics.

### 2.5. Training protocol

Two training pipelines were used (Supplementary Table S3). BEiT V2, ConvNeXt XLarge, EVA02, and EfficientNetV2 were fine-tuned in Keras with the AdamW optimizer [41], focal loss [42], which mitigates class imbalance by down-weighting well-classified examples, label smoothing of 0.1 [43], and class weights. The learning rate was reduced when the validation F1-score plateaued, and training stopped early when it had not improved for 15 epochs (maximum 150 epochs). Only the upper part of each pretrained network was unfrozen; because layer granularity differs between architectures, the number of trainable parameters was architecture-specific. Augmentation comprised random flips, affine transformation, hue–saturation–value and RGB shifts, brightness and contrast adjustment, and coarse dropout. The YOLO models were trained with the Ultralytics pipeline using its default optimizer selection and cross-entropy loss, a dropout of 0.3, the augmentation settings listed in Table S3, and all layers trainable. For orientation classification, horizontal and vertical flipping were disabled because either mirror operation converts a left-lateral view into a right-lateral one (a vertical flip is equivalent to a horizontal flip combined with a 180° rotation, so it also reverses the lateral side).

All training experiments were conducted on a single NVIDIA A100-SXM4-40GB GPU on the HAICORE partition of the KIT high-performance computing cluster. The software environment comprised Python 3.10 with TensorFlow/Keras and keras_cv_attention_models [39] for the Keras-based models, and PyTorch 2.0.1 with CUDA 11.7 for the Ultralytics YOLO models.

The best benchmark configuration (BEiT V2 on dataset version V1) was further tuned with Optuna [44] over 100 trials (tree-structured Parzen estimator sampler, median pruning, up to 50 epochs per trial), maximizing the validation weighted F1-score; the search space and selected values are given in Supplementary Table S4. This optimized model is hereafter referred to as the champion model.

### 2.6. Evaluation protocol

The weighted F1-score was used as the primary evaluation metric for the champion species model and the orientation models, as it accounts for class imbalance by weighting each class’s contribution by its support; overall accuracy was reported as a secondary metric. All metrics were computed at the image level; in addition, specimen-level accuracy was calculated by aggregating the predictions for all images of a specimen, using the mean class probability and majority vote. Architectures and preprocessing versions in the benchmark (Fig. 2) were compared using the validation macro F1-score, which gives equal weight to each class.

To assess the stability of model performance with respect to the composition of the training data, the combined training and validation pool (85% of the data) was divided into five stratified, specimen-grouped folds. For each fold, a BEiT V2 model was trained with the Optuna-optimized hyperparameters on the remaining four folds, using the held-out fold for early stopping, and was then evaluated on the same previously locked test set. The resulting mean and standard deviation therefore quantify variation in predictive performance across independently trained models on a common test set, rather than conventional cross-validation estimates based on independent test folds.

Final performance was evaluated on the locked test set (15%) using the champion model (BEiT V2, Optuna-optimized). The temporal holdout split served as an additional within-protocol evaluation. Per-class performance was analyzed using confusion matrices. Inference time of the champion model was measured after export to ONNX, using the ENIMAS prediction pipeline (batch size 1, 100 randomly selected test images, warm-up excluded) on a CPU-only workstation (Intel Core i7-13700, 64 GB RAM, ONNX Runtime 1.23.2).

As a preliminary check of transfer to newly acquired images, the champion model was also applied to specimens that were not part of the dataset and were photographed at the University of Padua after model training had been completed. This external test comprised 95 original images of 70 specimens from nine of the 17 scolytine taxa (Table S5), taken with three objective lenses (two at 1× and one at 0.5× magnification). Predictions were generated with the ENIMAS prediction pipeline described above, and each image was scored against the expert identification of the specimen. Because the number of specimens per taxon was small and unbalanced, the external test was treated as an indicative check rather than as a performance estimate.

### 2.7. Model interpretability

To assess which image regions contributed most to classification decisions, accumulated attention-rollout visualizations were generated for the champion species model (BEiT V2), following the attention-rollout principle proposed for transformer models [45]. Class activation maps were generated for the orientation model (YOLOv8x-cls) [46]. Visualizations were computed for correctly classified, misclassified, and ambiguous test images. This analysis served to assess whether the models concentrated on biologically meaningful features (e.g., pronotum, elytra, body outline, and appendage arrangement; [11,12]) or also assigned relevance to background, segmentation boundaries, and acquisition-related context.

## 3. Results

### 3.1. Species classification and preprocessing effects

Across 36 model–dataset combinations, species classification performance was highest on the original Entomoscope images (Fig. 2). BEiT V2 achieved the highest validation macro F1-score, reaching 99.74% on dataset version V1. The YOLO11-cls variants, EVA02, and EfficientNetV2 also performed strongly on V1, with validation macro F1-scores above 98%, whereas ConvNeXt XLarge showed lower overall performance.

The preprocessing comparison showed that most architectures performed best on original or minimally processed images. Cropping, background standardization, or the combination of both generally reduced performance, but the decrease was moderate for the strongest models. For BEiT V2, validation macro F1-score decreased from 99.74% on original images to 98.64% on uniform-background images. Each score comes from a single training run evaluated on one validation split, so small differences among the strongest models should be read as descriptive rather than as a reliable ranking.

Based on the benchmark, BEiT V2 trained on V1 was selected as the champion configuration for hyperparameter optimization and further validation.

**Fig. 2.**
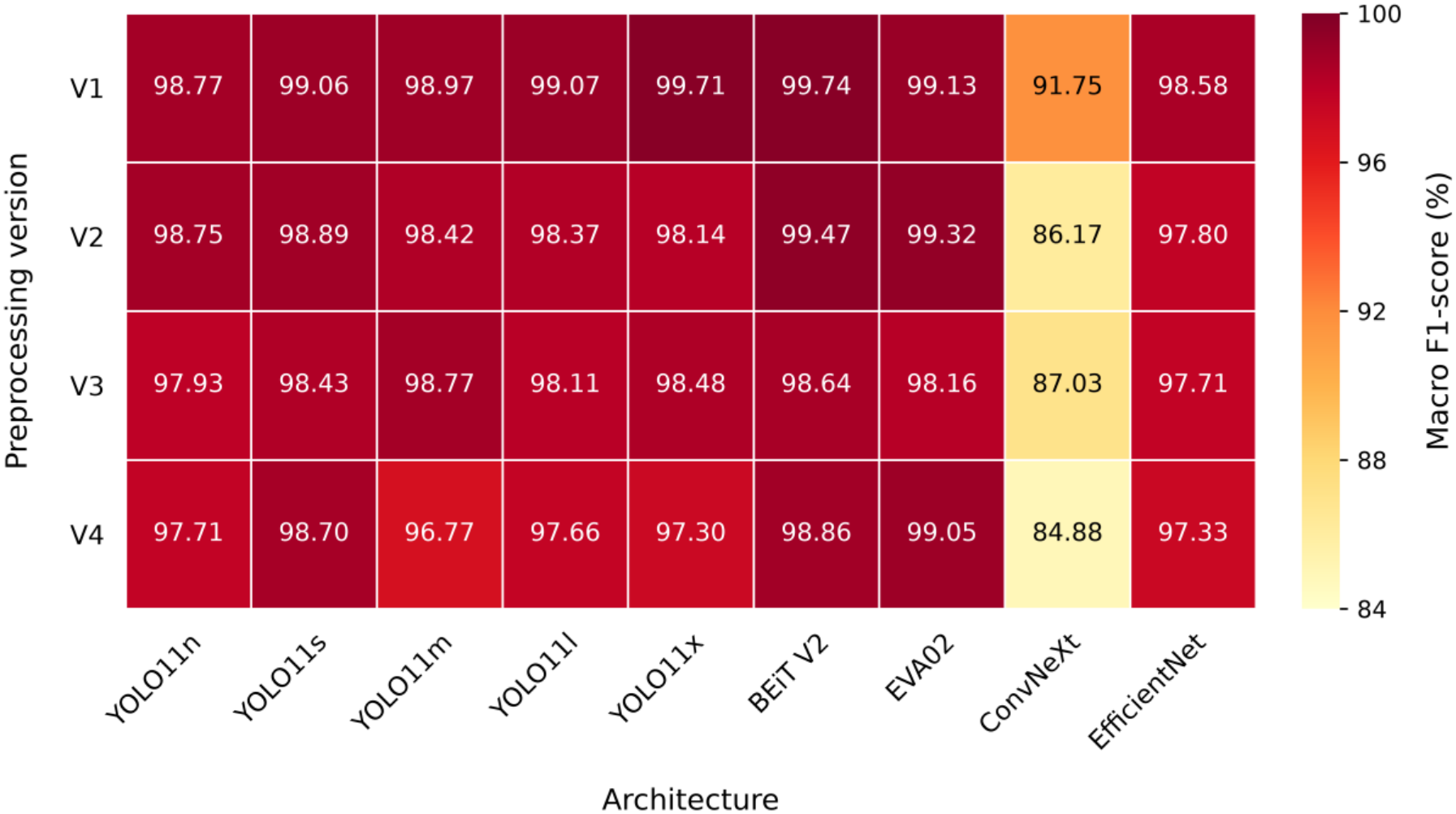
Validation macro F1-scores (%) for nine deep learning architectures evaluated on four dataset preprocessing versions (V1, original images; V2, cropped to the specimen; V3, uniform background; V4, cropped + uniform background). Darker colors indicate higher F1-scores. BEiT V2 on V1 achieved the highest score (99.74%).

### 3.2. Validation of the champion species model

The Optuna-optimized BEiT V2 model achieved a validation weighted F1-score of 99.31% on 853 images and a held-out test weighted F1-score of 98.57% on 833 images (Table 2), with a test accuracy of 98.56%. The selected hyperparameters are listed in Table S4.

**Table 2.** Evaluation of the selected species and orientation classifiers. Species classification used BEiT V2 on dataset version V1 (original Entomoscope images); orientation classification used YOLOv8x-cls and YOLO11x-cls. All scores are weighted F1 (%). The five-fold models were evaluated on the same 833-image test set; SD, sample standard deviation across models. The temporal holdout test set contained only the 17 scolytine taxa. —, not reported.

| **Evaluation** | **Model** | **Validation weighted F1 (%)** | **Test weighted F1 (%)** |
|---|---|---|---|
| **Species classification (20 classes)** |  |  |  |
| Optimized model | BEiT V2 | 99.31 | 98.57 |
| Five-fold models (mean ± SD) | BEiT V2 | — | 98.60 ± 0.43 |
| Temporal holdout | BEiT V2 | — | 99.07 |
| **Orientation classification (4 classes)** |  |  |  |
| — | YOLOv8x-cls | 98.12 | 98.11 |
| — | YOLO11x-cls | 97.58 | 96.90 |

The five-fold specimen-grouped stability analysis showed that high performance was not restricted to a single development split. The five-fold models achieved test weighted F1-scores from 97.93% to 99.04%, with a mean of 98.60% (SD 0.43 percentage points; Table S1).

On the 747 temporal test images, which covered only the 17 scolytine taxa, the temporal model achieved a weighted F1-score of 99.07%; this score is therefore not directly comparable with the 20-class test score.

The per-class confusion matrix for the optimized BEiT V2 model is provided in Fig. S1, and per-class precision, recall, F1-score, and support in Supplementary Table S2. The lowest per-class recall was 85.7% for the pooled “Other bark beetles” class (28 test images), followed by 86.0% for *Ips cembrae* (43 test images) and 93.8% for *Gnathotrichus materiarius* (16 test images); recall for all remaining classes was at least 98.4%. Six of the 12 misclassified images were *I. cembrae* images from two specimens, all classified as *I. amitinus*. The 100% F1-score for *Xyleborus monographus* refers to male specimens only, because no female was in the test set (Section 4). At the specimen level, the 833 test images represented 340 specimens; 99.4% of specimens were classified correctly using the mean class probability and 99.1% using majority vote, compared with 98.6% image-level accuracy. With mean-probability aggregation, two specimens were misclassified: the *Orthotomicus proximus* specimen in the pooled class and one *Ips cembrae* specimen.

On the preliminary external test (Section 2.6; Table S5), accuracy depended on where the dataset images of each taxon had been acquired. Test images of *Ips cembrae* and *Gnathotrichus materiarius*, whose dataset images were acquired mainly at Padua (68% and 91%), were classified correctly in 33 of 34 cases, whereas only 6 of the 43 test images of taxa imaged entirely at KIT were correct; 33 of the remaining 37 were assigned to one of the four Padua-imaged taxa (Section 2.1). *Ips sexdentatus*, imaged entirely at Padua, was the exception, with 4 of 18 images correct; 16 of its 18 test images had been taken at 0.5× rather than 1× magnification. Overall, 43 of 95 images (45.3%) were classified correctly, a figure that mainly reflects the taxon composition of this small, unbalanced test set.

The champion model (637 MB FP16 ONNX file) required a median of 171 ms per image for inference (mean 218 ms) and 439 ms per image including image decoding and resizing, corresponding to ≈2.3 images s⁻¹ without a GPU. Classification therefore adds less than a second per image to the imaging workflow.

### 3.3. Model interpretability

Accumulated attention-rollout visualizations for the BEiT V2 species model usually assigned high relevance to specimen regions, including the body outline, appendages, and internal body structures (Fig. 3a). In some V1 images, relevance was also visible in surrounding substrate or off-specimen regions. In additional visualizations for the uniform-background model (not shown), off-specimen relevance decreased, though segmentation boundaries and edge regions sometimes became more prominent. For orientation classification, the YOLOv8x-cls class activation map was concentrated primarily on the specimen (Fig. 3b).

**Fig. 3.**
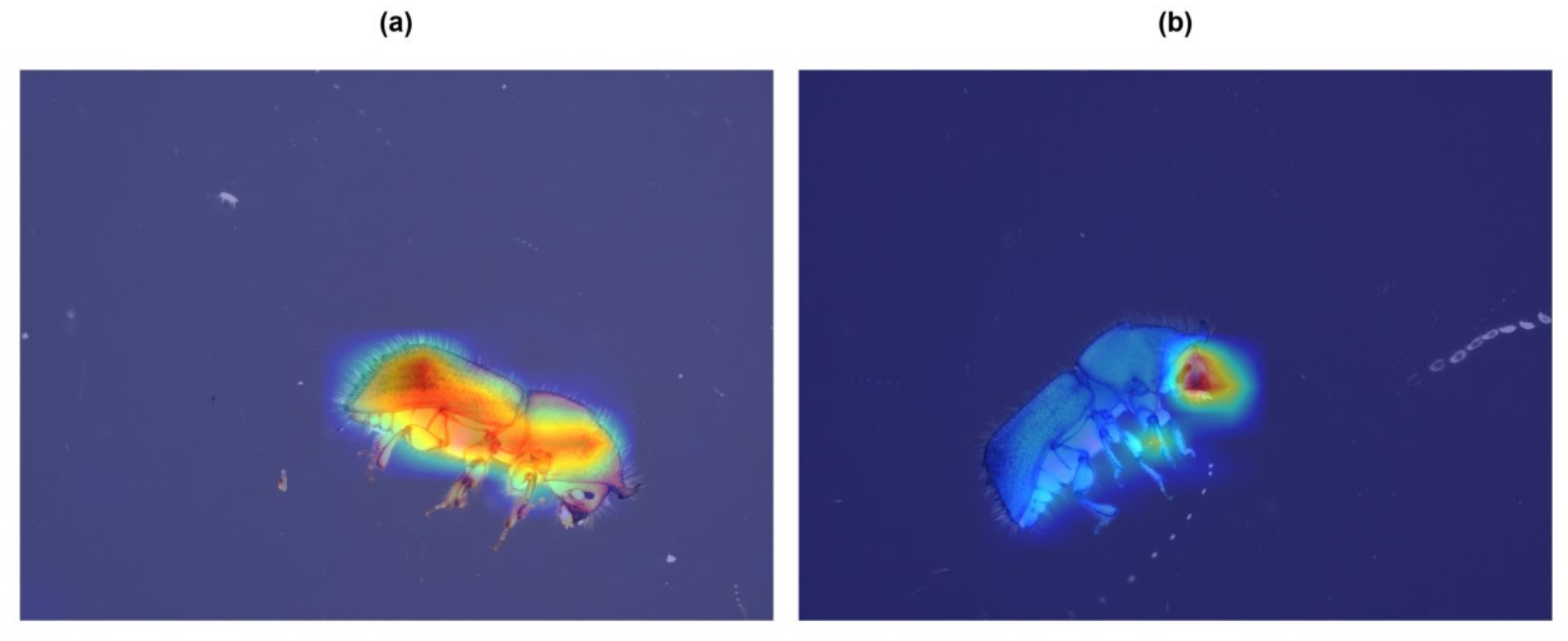
(a) Accumulated attention-rollout visualization for the BEiT V2 species model on an original Entomoscope image. (b) Class activation map for the YOLOv8x-cls orientation model. Relevance is concentrated mainly on the specimen in both panels; for the species model, other rollout examples and the preprocessing experiments indicate some contribution from image context (Sections 3.3 and 4).

### 3.4. Orientation classification

For four-class orientation classification, YOLOv8x-cls achieved a validation weighted F1-score of 98.12% and a test weighted F1-score of 98.11% (Table 2; Fig. S2). YOLO11x-cls also performed well, but was lower on both validation (97.58%) and test (96.90%) sets. Fourteen of the 741 test images were misclassified, including one left-lateral image predicted as right lateral and one right-lateral image predicted as left lateral; the remaining errors involved dorsal, ventral, and lateral views (Fig. S2).

## 4. Discussion

This study demonstrates that scolytine species can be classified with high accuracy from standardized Entomoscope images when the model is trained and evaluated within the same controlled laboratory imaging workflow. The optimized BEiT V2 model achieved 98.57% weighted F1-score on the held-out test set, and the five models trained on specimen-grouped data partitions achieved a mean test weighted F1-score of 98.60%. These values indicate that modern deep learning models can separate fine-grained scolytine taxa under controlled imaging conditions, despite small body size, high morphological similarity, orientation variation, and class imbalance. The five species non-native to Europe were also classified reliably, with test F1-scores of 96.8–100% (Table S2). Half of the 12 test errors involved *Ips cembrae*: six images from two specimens were classified as the congeneric *I. amitinus*, which reduced recall for *I. cembrae* to 86.0% and precision for *I. amitinus* to 82.4%. All six images were acquired at KIT, whereas most *I. cembrae* images (68%) and all *I. amitinus* images were acquired at Padua, so both morphological similarity within the genus and the acquisition setup may have contributed. The inclusion of non-native species demonstrates the relevance of the approach to phytosanitary screening, although each was represented by a limited number of specimens, and its operational performance for early detection still requires validation under representative surveillance conditions.

The preprocessing experiments are central to interpreting the high performance. Models performed best on original Entomoscope images, but performance remained high when the background was standardized (Section 3.1). This moderate decrease shows that specimen appearance retained substantial predictive information, while the original acquisition context still provided additional signal. It does not establish the relative contribution of morphology, because a uniform background removes only part of the acquisition context: color balance, illumination, and specimen scale remain in the segmented specimen. The attention-rollout visualizations supported this interpretation: relevance was usually concentrated on the specimen, but some original images also showed relevance in substrate, corner, or other off-specimen regions.

The BEiT V2 model trained on original images was selected as the champion because it achieved the highest benchmark performance; it was therefore the configuration carried through hyperparameter optimization, locked test evaluation, the five-fold specimen-grouped stability analysis, and temporal holdout testing. The uniform-background model is better interpreted as an ablation that tests how much performance remains after suppressing the acquisition context. Background standardization is not automatically a cleaner biological representation: segmentation can alter fine boundary structures, remove hairs or setae, and introduce edge artifacts. Because diagnostic characters in scolytines are often marginal (e.g., pronotal teeth, declivity spines, and setae) [11,12], such preprocessing can also remove information that a taxonomist would consider meaningful.

The original images were acquired under controlled laboratory conditions, so the background was relatively stable rather than highly cluttered. In this setting, stable background, scale, illumination, and imaging geometry are part of the acquisition protocol and may help produce repeatable predictions, but their contribution limits the claim that the classifier has learned only transferable morphological characters. The model is highly effective for images acquired under the same standardized protocol and on the same imaging setup as the training images of each taxon; deployment to cluttered backgrounds, other imaging systems, or field images requires matched validation, retraining on representative images, or a uniform-background training and testing protocol.

The temporal holdout experiment provides a useful but bounded robustness check. High performance on the most recently acquired specimens suggests that the model did not collapse when evaluated on later imaging sessions from the same workflow. However, this split does not test field images, smartphone photographs, museum images under different lighting conditions, or images from other microscope systems. Because the chronological split was made separately within each taxon rather than globally by imaging session, specimens of different taxa imaged in the same session could occur in both the training and test subsets, so the temporal test is not fully session-independent.

The preliminary external test (Section 3.2; Table S5) showed that transfer to new images depended on where each taxon had been imaged: taxa imaged mainly at Padua were recognized almost perfectly on new Padua images, apart from *Ips sexdentatus* (see below), whereas taxa imaged only at KIT were mostly assigned to Padua-imaged taxa (Fig. 4). The main test set points in the same direction: for the two taxa imaged mainly at Padua (*I. cembrae* and *G. materiarius*), all 39 Padua-acquired images were classified correctly, but 7 of the 20 KIT-acquired images were misclassified. Together, the two observations indicate that the model partly associates setup-specific image properties, such as background color, illumination, and specimen scale, with particular taxa, because most taxa were imaged on only one setup. In Fig. 4, for example, the dataset images of *Xylosandrus crassiusculus* were acquired at KIT on a gray background, with the specimen filling most of the frame, whereas the new Padua images show a smaller specimen on a blue background. The low accuracy for *Ips sexdentatus*, imaged entirely at Padua but tested mostly at 0.5× rather than 1× magnification, suggests that specimen scale also matters. The external test was small and unbalanced, so its per-taxon accuracies are indicative only, but the direction of the effect was consistent across the remaining taxa. The current model is therefore specific to the imaging setups represented in its training data, not a general Entomoscope classifier. A more widely applicable model will require training images of every taxon from more than one setup, with matched magnification and comparable background and illumination; validation that holds out entire imaging setups; and, where setups cannot be matched, preprocessing that normalizes color and specimen scale. A balanced external test, with similar numbers of specimens per taxon photographed on each setup, would then show whether such a model generalizes across setups.

**Fig. 4.**
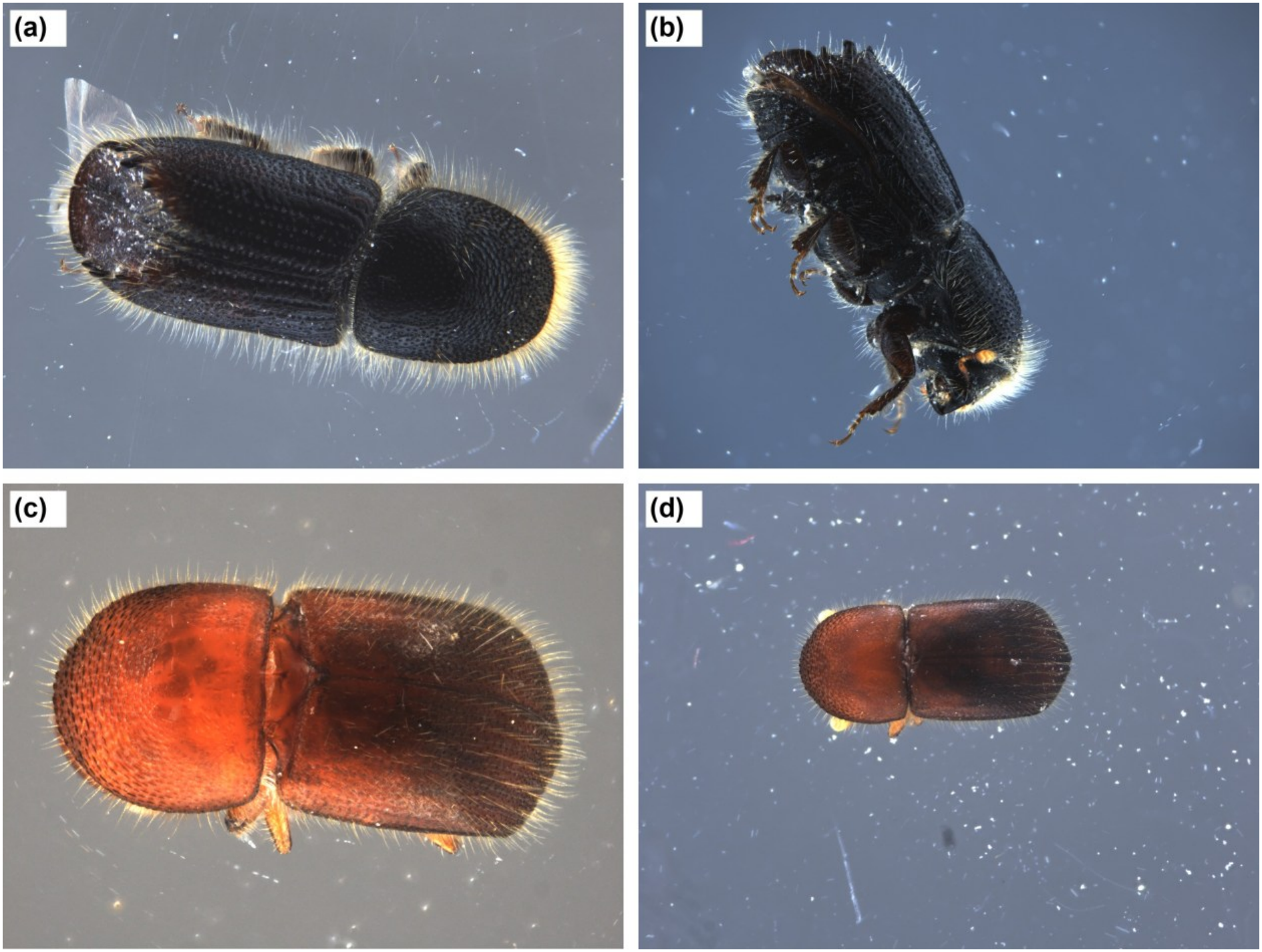
Examples from the preliminary external test (Sections 3.2 and 4; Table S5). (a) Dataset image of *Ips cembrae* acquired at Padua and (b) new Padua image of another *I. cembrae* specimen, classified correctly. (c) Dataset image of *Xylosandrus crassiusculus* acquired at KIT and (d) new Padua image of another *X. crassiusculus* specimen, classified as *Gnathotrichus materiarius*. Images are shown uncropped, as used for classification.

Orientation classification also performed strongly (98.11% test weighted F1-score for YOLOv8x-cls), and only two of the 14 test errors confused left and right lateral views (Section 3.4). Automated orientation recognition can support image curation, quality control, selection of suitable views for species classification, and future modules for morphometrics or sex-specific analyses. Some specimens will lie between canonical views; following a previously proposed robotic triage workflow [24], such cases can be flagged by retaining a plausible second-ranked orientation as a secondary label when it exceeds a small confidence threshold.

Together, the species and orientation results provide a laboratory-validated component for smart forest-pest monitoring. A potential operational workflow would image preserved trap specimens under the same standardized protocol on an imaging setup on which all candidate taxa are represented in the training data, use species and orientation predictions for first-pass organization, and refer uncertain or high-risk cases for expert or molecular confirmation. Here, triage refers to this pre-sorting step, in which only uncertain or high-risk specimens are passed to a taxonomist. Such a workflow could help phytosanitary inspectors pre-identify specimens from surveillance catches. Multi-lure traps at ports and other entry points have already shown strong potential for early detection and generic surveillance of non-native bark and wood-boring beetles [47,48]. This approach preserves specimens as vouchers and could reduce manual triage workload, but confidence calibration and unknown-taxon rejection must be validated before operational deployment.

Several limitations remain. First, this is a closed-set classifier: unknown taxa outside the training classes require confidence thresholding, rejection, or open-set handling before operational use. A practical deployment version should report calibrated confidence, reject low-confidence images for expert review, and evaluate out-of-distribution detection with taxa deliberately withheld from training. The test set already illustrates this: all four images of an *Orthotomicus proximus* specimen, a species absent from the training data and assigned to the pooled “Other bark beetles” class, were misclassified, three of them as *Hylurgus micklitzi* (Fig. S1). This specimen had been photographed within the *Hylurgus micklitzi* image series and was originally labeled as that species (Section 2.3), so these predictions probably reflect shared acquisition context rather than morphological similarity. Second, some classes are represented by fewer images than others, and the pooled “Other bark beetles” class is taxonomically heterogeneous by design. Third, except for a single female specimen, all *Xyleborus monographus* images showed males. Because xyleborine ambrosia beetles are strongly sexually dimorphic and trap catches consist almost entirely of dispersing females [30], performance on female *Xyleborus monographus* must be confirmed before the model is applied to trap samples. Fourth, acquisition setup and taxon are confounded, because most taxa were imaged on only one of the two imaging setups (Section 2.1). The preprocessing experiments cannot separate morphology from such setup-specific cues, and the external test shows that these cues affect predictions. Beyond the multi-setup training and validation outlined above, future work should expand taxonomic coverage, integrate expert or molecular validation where needed, and assess sex classification only when larger, independently validated datasets are available.

## 5. Conclusions

We present a controlled image-based deep learning workflow for scolytine species and orientation classification. Across benchmarking, optimization, the five-fold stability analysis, and temporal holdout evaluation, standardized Entomoscope imaging supported accurate, non-destructive scolytine screening, and the separate orientation classifier extended the workflow toward automated image curation. Preprocessing experiments and attention-rollout visualizations showed that beetle morphology provided substantial predictive signal, while acquisition context also contributed, and the two could not be fully separated. A preliminary external test showed that this context includes setup-specific image properties: on newly acquired images, accuracy was high only for taxa whose training images came from the same imaging setup. The pipeline is therefore best understood as a high-performing classifier for standardized Entomoscope imagery acquired under its training conditions and a technical basis for future smart forest-pest monitoring. Broader deployment will require training images from multiple imaging setups, external validation, uncertainty handling, expanded taxonomic coverage, and expert or molecular confirmation.

## Declaration of generative AI and AI-assisted technologies in the manuscript preparation process

During the preparation of this work, the authors used Claude (Anthropic) for language refinement and manuscript structuring. After using this tool, the authors reviewed and edited the content as needed and take full responsibility for the content of the publication.

## Data Availability

The image dataset, including verified labels, specimen identifiers, data-split assignments, and orientation labels, is available on Zenodo [31]. The trained species and orientation models are available in the same Zenodo record [31]. The inference and evaluation code is available on GitLab (https://gitlab.kit.edu/kit/iai/ber/barkbeetle-classifier) [49], and version 1.0.0 is archived in the same Zenodo record [31].

## Acknowledgements

We thank Andrea Beltramini and Andree Cappellari (University of Padua) for photographing the specimens used in the preliminary external test.

## CRediT authorship contribution statement

Hossein Shirali: Conceptualization, Methodology, Software, Formal analysis, Investigation, Data curation, Visualization, Writing – original draft. Nils Beyer: Software, Investigation, Formal analysis, Data curation, Writing – review and editing. Andrea Battisti: Writing – review and editing. Manuela Branco: Resources, Writing – review and editing. Tim Burzlaff: Resources, Writing – review and editing. Valerio Caruso: Resources, Writing – review and editing. Massimo Faccoli: Investigation, Validation, Resources, Writing – review and editing. Jörg Müller: Resources, Writing – review and editing. Davide Rassati: Investigation, Resources, Validation, Writing – review and editing. Alain Roques: Resources, Writing – review and editing. Markus Reischl: Methodology, Supervision, Writing – review and editing. Peter H. W. Biedermann: Resources, Supervision, Writing – review and editing. Christian Pylatiuk: Conceptualization, Supervision, Project administration, Funding acquisition, Writing – review and editing.

## Ethics statement

No human participants, vertebrate animals, or live regulated animals were used in this study. The work used preserved insect specimens; therefore, no animal ethics approval was required.

## Supplementary Material

**Fig. S1.**
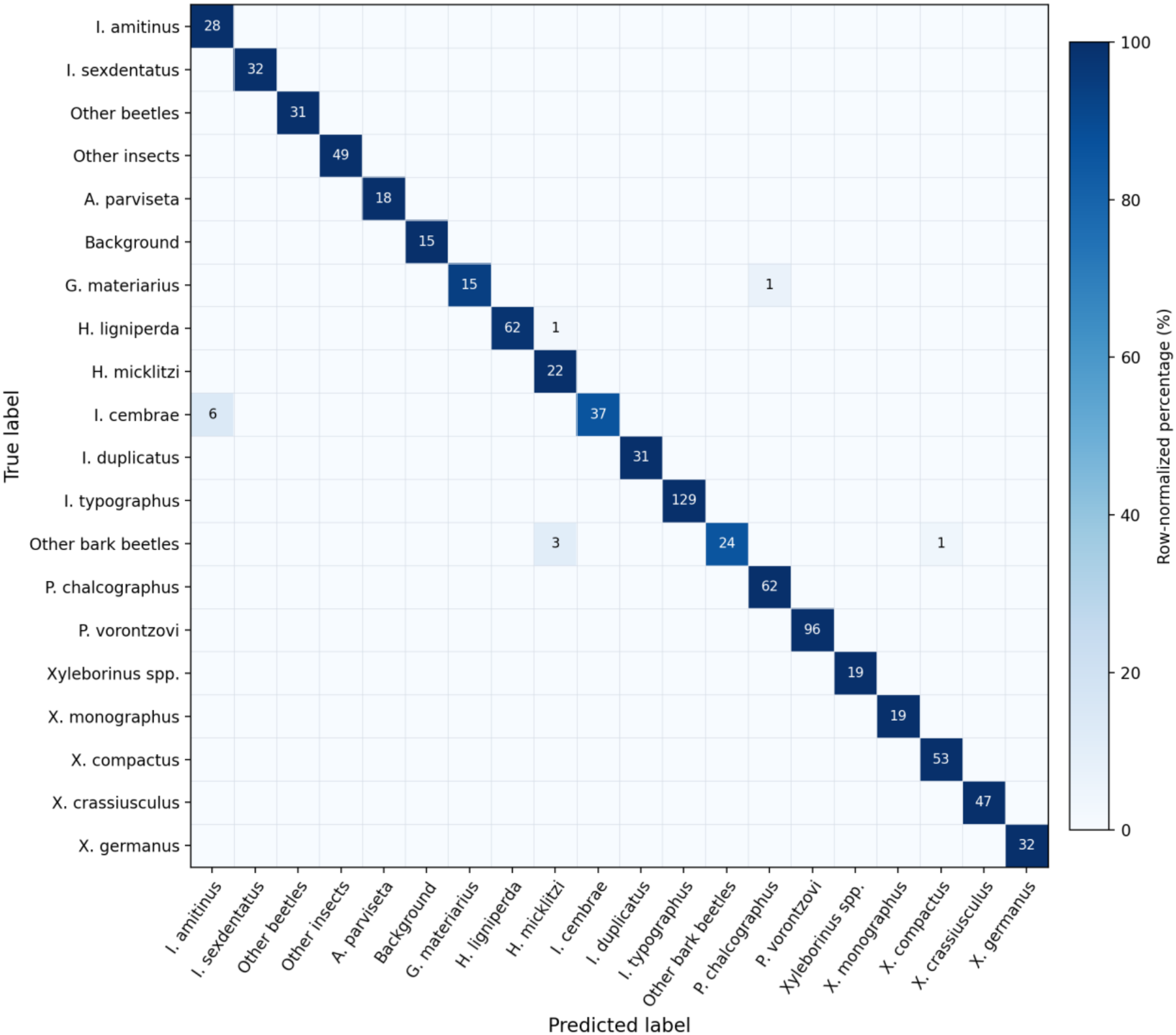
Species-classification confusion matrix for the Optuna-optimized BEiT V2 model on the 833-image held-out test set. Rows are true labels and columns are predicted labels. Cell colors show row-normalized percentages, and annotations show image counts. Taxon names are abbreviated for readability.

**Fig. S2.**
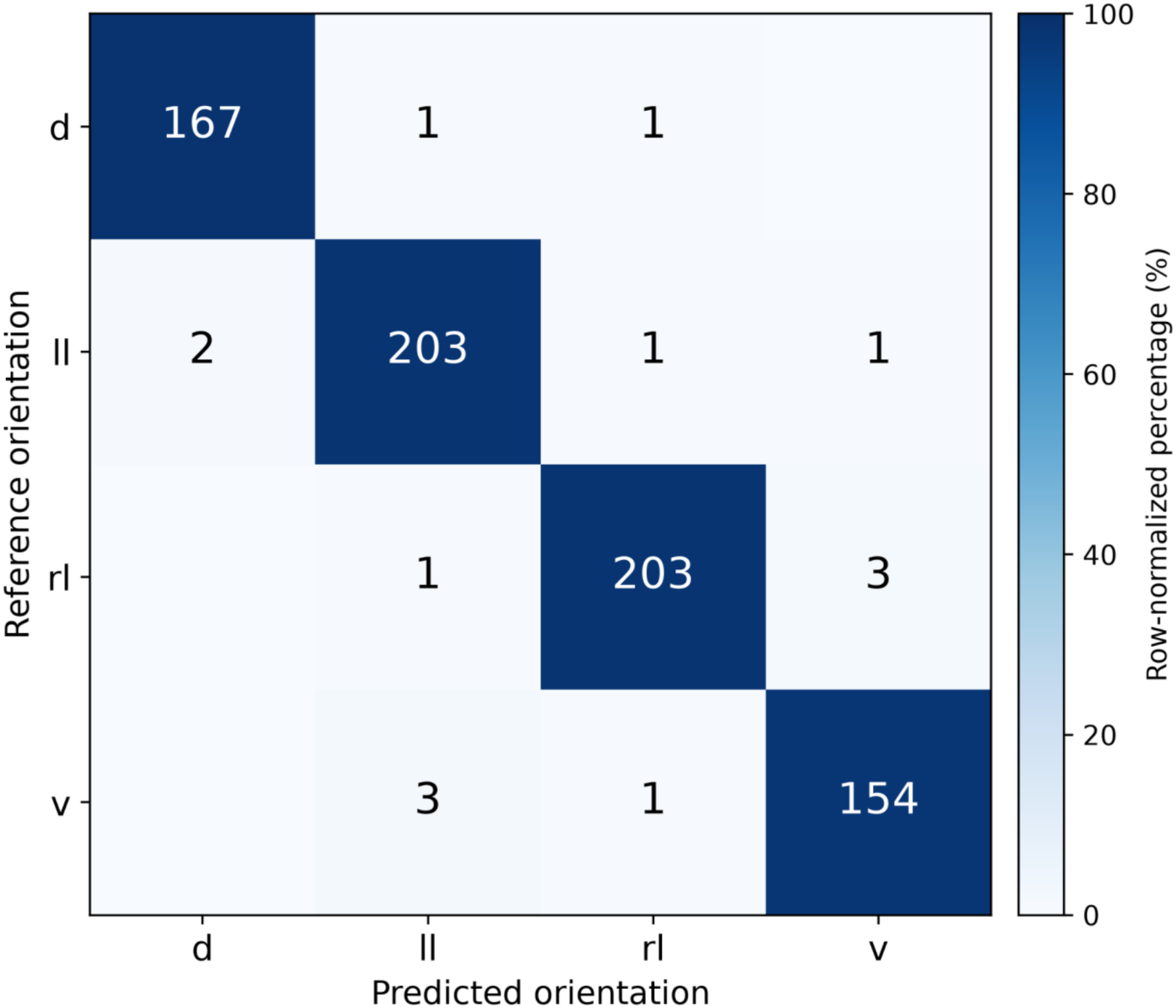
Orientation-classification confusion matrix for YOLOv8x-cls on the 741-image test set. Rows are reference orientations, and columns are predicted orientations. The labels denote dorsal (d), left lateral (ll), right lateral (rl), and ventral (v). Cell colors show row-normalized percentages, and annotations show image counts.

## Supplementary Tables

**Table S1.**
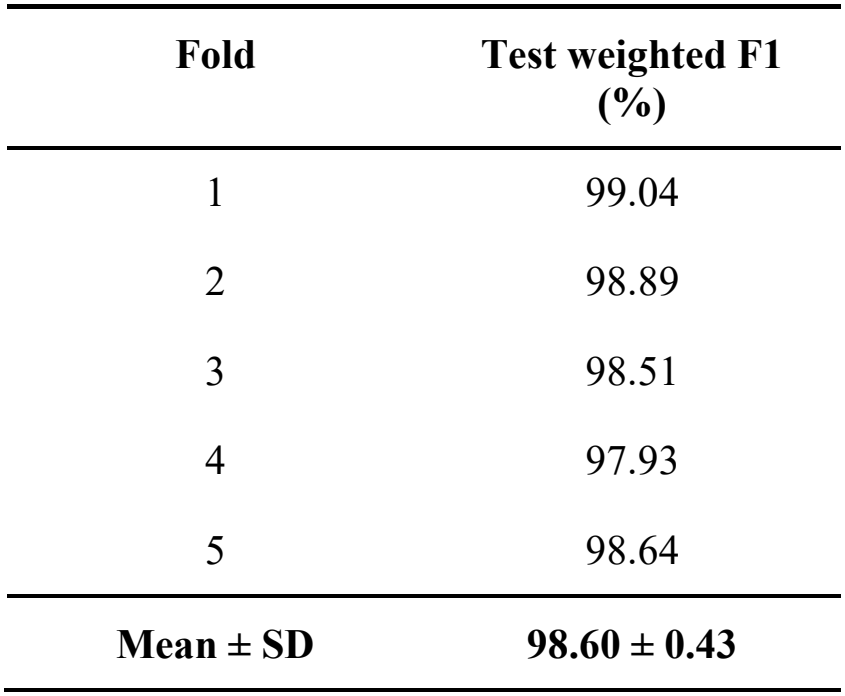
Test weighted F1-scores of the five specimen-grouped fold models (BEiT V2, dataset V1, Optuna-optimized hyperparameters), each evaluated on the same 833-image held-out test set. SD, sample standard deviation (k − 1 denominator).

**Table S2.** Per-class precision, recall, F1-score, and support for the Optuna-optimized BEiT V2 species classifier on the held-out test set. The unrounded weighted F1-score is 98.57%. All *Xyleborus monographus* test images show males; the only female specimen was in the validation split, so performance on females is untested.

| **Taxon or image class** | **Precision (%)** | **Recall (%)** | **F1 (%)** | **Support (n)** |
|---|---|---|---|---|
| *Amasa parviseta* | 100.0 | 100.0 | 100.0 | 18 |
| *Gnathotrichus materiarius* | 100.0 | 93.8 | 96.8 | 16 |
| *Hylurgus ligniperda* | 100.0 | 98.4 | 99.2 | 63 |
| *Hylurgus micklitzi* | 84.6 | 100.0 | 91.7 | 22 |
| *Ips amitinus* | 82.4 | 100.0 | 90.3 | 28 |
| *Ips cembrae* | 100.0 | 86.0 | 92.5 | 43 |
| *Ips duplicatus* | 100.0 | 100.0 | 100.0 | 31 |
| *Ips sexdentatus* | 100.0 | 100.0 | 100.0 | 32 |
| *Ips typographus* | 100.0 | 100.0 | 100.0 | 129 |
| *Pityogenes chalcographus* | 98.4 | 100.0 | 99.2 | 62 |
| *Pityokteines vorontzovi* | 100.0 | 100.0 | 100.0 | 96 |
| *Xyleborinus* spp. | 100.0 | 100.0 | 100.0 | 19 |
| *Xyleborus monographus* | 100.0 | 100.0 | 100.0 | 19 |
| *Xylosandrus compactus* | 98.1 | 100.0 | 99.1 | 53 |
| *Xylosandrus crassiusculus* | 100.0 | 100.0 | 100.0 | 47 |
| *Xylosandrus germanus* | 100.0 | 100.0 | 100.0 | 32 |
| Other bark beetles (pooled) | 100.0 | 85.7 | 92.3 | 28 |
| Background | 100.0 | 100.0 | 100.0 | 15 |
| Other beetles | 100.0 | 100.0 | 100.0 | 31 |
| Other insects | 100.0 | 100.0 | 100.0 | 49 |
| **Weighted average** | **98.8** | **98.6** | **98.6** | **833** |

**Table S3.** Training settings of the benchmarked architectures. All models were initialized with ImageNet-pretrained weights. For the champion BEiT V2 model, the Optuna-selected values in Table S4 replaced the corresponding benchmark settings.

| **Setting** | **Keras-based models** | **Ultralytics YOLO models** |
|---|---|---|
| Models | BEiT V2-Large/16, ConvNeXt XLarge, EVA02, EfficientNetV2-L | YOLO11-cls (n, s, m, l, x); YOLOv8x-cls and YOLO11x-cls (orientation) |
| Implementation | TensorFlow; keras_cv_attention_models [39] | PyTorch; Ultralytics [32] |
| Input size (pixels) | 224 × 224 (EVA02: 448 × 448) | 640 × 640 |
| Batch size | 32 (BEiT V2, EVA02); 16 (ConvNeXt XLarge, EfficientNetV2-L) | 16 |
| Optimizer | AdamW (β1 = 0.9, β2 = 0.999); learning rate 1 × 10<sup>-4</sup>; weight decay 4 × 10<sup>-3</sup> | AdamW (β1 = 0.9, β2 = 0.999; selected automatically by Ultralytics); learning rate 4.17 × 10<sup>-4</sup> (species) or 1.25 × 10<sup>-3</sup> (orientation) with 3 warm-up epochs and linear decay; weight decay 5 × 10<sup>-4</sup> |
| Regularization | Dropout 0.3; L2 5 × 10<sup>-4</sup> | Dropout 0.3 |
| Loss | Focal loss (γ = 2, α = 0.25); label smoothing 0.1; class weights | Cross-entropy |
| Trainable layers | Upper layers only (architecture-specific) | All layers |
| Augmentation | Flips, affine transformation, hue–saturation–value and RGB shifts, brightness/contrast, coarse dropout | Random resized crop (area 0.9–1.0), horizontal and vertical flips (p = 0.5), color jitter (hue 0.1, saturation 0.2, brightness and contrast 0.1), random erasing (p = 0.4); orientation: no flips, random erasing (p = 0.3) |
| Epochs and early stopping | Max. 150; learning-rate reduction and early stopping on validation F1-score (patience 15) | Max. 150; early stopping (patience 15) |
| Random seed | 42 | 0 |

**Table S4.** Optuna search ranges and selected hyperparameter values for the BEiT V2 species classifier. The optimization objective was validation weighted F1-score; 100 trials were conducted.

| **Parameter** | **Search space** | **Optimized value** |
|---|---|---|
| Learning rate | 1×10<sup>−5</sup>–1×10<sup>−3</sup>, log scale | 4.85×10<sup>−5</sup> |
| Weight decay | 1×10<sup>−4</sup>–1×10<sup>−2</sup>, log scale | 2.25×10<sup>−4</sup> |
| Dropout | 0.10–0.50, step 0.05 | 0.20 |
| Fine-tuned layers | 20–50%, step 10% | 40% |
| Focal-loss γ | 1.0–4.0, step 0.5 | 3.0 |
| Focal-loss α | 0.10–0.50, step 0.05 | 0.45 |
| Brightness/contrast probability | 0.40–0.60, step 0.10 | 0.50 |
| Brightness limit | 0.10–0.30, step 0.05 | 0.30 |
| CoarseDropout probability | 0.30–0.70, step 0.10 | 0.60 |
| CoarseDropout maximum holes | 4–12, step 2 | 4 |
| CoarseDropout maximum height | 30–60 pixels, step 10 | 30 pixels |

**Table S5.** Preliminary external test of the champion BEiT V2 species model on original images of specimens that were not part of the dataset, photographed at the University of Padua (Section 2.6). Padua share, percentage of the dataset images of each taxon acquired at Padua. All images were taken at 1× magnification except 16 of the 18 *Ips sexdentatus* images (0.5×). *Xyleborinus* test specimens were *Xyleborinus saxesenii*, scored as correct when predicted as *Xyleborinus* spp. —, none.

| **Taxon** | **Padua share (%)** | **Test images (specimens)** | **Correct images, n (%)** | **Most frequent misclassification (n)** |
|---|---|---|---|---|
| *Gnathotrichus materiarius* | 91 | 12 (8) | 11 (91.7) | Other bark beetles (1) |
| *Hylurgus ligniperda* | 0 | 2 (1) | 0 (0.0) | *H. micklitzi* (2) |
| *Hylurgus micklitzi* | 0 | 5 (3) | 2 (40.0) | Three taxa (1 each) |
| *Ips cembrae* | 68 | 22 (12) | 22 (100.0) | — |
| *Ips sexdentatus* | 100 | 18 (17) | 4 (22.2) | *I. cembrae* (8) |
| *Ips typographus* | 0 | 11 (7) | 4 (36.4) | *I. cembrae* (7) |
| *Xyleborinus* spp. | 0 | 3 (3) | 0 (0.0) | Three classes (1 each) |
| *Xylosandrus crassiusculus* | 0 | 19 (18) | 0 (0.0) | *G. materiarius* (13) |
| *Xylosandrus germanus* | 0 | 3 (1) | 0 (0.0) | Three taxa (1 each) |
| **Total** | **—** | **95 (70)** | **43 (45.3)** | **—** |

## References

[1] T. Hlásny, L. König, P. Krokene, M. Lindner, C. Montagné-Huck, J. Müller, H. Qin, K.F. Raffa, M.-J. Schelhaas, M. Svoboda, H. Viiri, R. Seidl, Bark beetle outbreaks in Europe: State of knowledge and ways forward for management, Curr. For. Rep. 7 (2021) 138–165. 10.1007/s40725-021-00142-x.

[2] L.R. Kirkendall, M. Faccoli, Bark beetles and pinhole borers (Curculionidae, Scolytinae, Platypodinae) alien to Europe, ZooKeys 56 (2010) 227–251. 10.3897/zookeys.56.529.

[3] M.V. Lantschner, J.C. Corley, A.M. Liebhold, Drivers of global Scolytinae invasion patterns, Ecol. Appl. 30 (2020) e02103. 10.1002/eap.2103.

[4] D.S. Pureswaran, N. Meurisse, D. Rassati, A.M. Liebhold, M. Faccoli, Climate change and invasions by nonnative bark and ambrosia beetles, in: K.J.K. Gandhi, R.W. Hofstetter (Eds.), Bark Beetle Management, Ecology, and Climate Change, Academic Press, 2022, pp. 3–30. 10.1016/B978-0-12-822145-7.00002-7.

[5] J. Hulcr, R.R. Dunn, The sudden emergence of pathogenicity in insect–fungus symbioses threatens naive forest ecosystems, Proc. R. Soc. B 278 (2011) 2866–2873. 10.1098/rspb.2011.1130.

[6] D.F. Gomez, R.J. Rabaglia, K.E.O. Fairbanks, J. Hulcr, North American Xyleborini north of Mexico: a review and key to genera and species (Coleoptera, Curculionidae, Scolytinae), ZooKeys 768 (2018) 19–68. 10.3897/zookeys.768.24697.

[7] R.J. Rabaglia, A.I. Cognato, E.R. Hoebeke, C.W. Johnson, J.R. LaBonte, M.E. Carter, J.J. Vlach, Early detection and rapid response: a 10-year summary of the USDA Forest Service program of surveillance for non-native bark and ambrosia beetles, Am. Entomol. 65 (2019) 29–42. 10.1093/ae/tmz015.

[8] European Parliament and Council of the European Union, Regulation (EU) 2016/2031 of 26 October 2016 on protective measures against pests of plants, Off. J. Eur. Union L 317 (2016) 4–104. https://eur-lex.europa.eu/eli/reg/2016/2031/oj (accessed 24 July 2026).

[9] European Commission, Commission Implementing Regulation (EU) 2019/2072 of 28 November 2019 establishing uniform conditions for the implementation of Regulation (EU) 2016/2031 as regards protective measures against pests of plants, Off. J. Eur. Union L 319 (2019) 1–279. https://eur-lex.europa.eu/eli/reg_impl/2019/2072/oj (accessed 24 July 2026).

[10] EFSA Panel on Plant Health (PLH), Pest categorisation of non-EU Scolytinae on non-coniferous hosts, EFSA J. 22 (2024) e8889. 10.2903/j.efsa.2024.8889.

[11] M. Knížek, R. Beaver, Taxonomy and systematics of bark and ambrosia beetles, in: F. Lieutier, K.R. Day, A. Battisti, J.-C. Grégoire, H.F. Evans (Eds.), Bark and Wood Boring Insects in Living Trees in Europe, a Synthesis, Springer, 2004, pp. 41–54. 10.1007/978-1-4020-2241-8_5.

[12] J. Hulcr, T.H. Atkinson, A.I. Cognato, B.H. Jordal, D.D. McKenna, Morphology, taxonomy, and phylogenetics of bark beetles, in: F.E. Vega, R.W. Hofstetter (Eds.), Bark Beetles: Biology and Ecology of Native and Invasive Species, Academic Press, 2015, pp. 41–84. 10.1016/B978-0-12-417156-5.00002-2.

[13] M. Becker, S. König, B. Hoppe, A simple PCR-based approach for rapid detection of *Ips typographus* and *Ips duplicatus* in the presence of (associated) symbionts and parasites, J. Plant Dis. Prot. 128 (2021) 527–534. 10.1007/s41348-020-00388-w.

[14] I. Lertrusdachakul, P.-E. Leni, R. Gschwind, C. Bertheau, Deep learning for genera-level bark beetle taxonomic classification, For. Ecol. Manage. 598 (2025) 123190. 10.1016/j.foreco.2025.123190.

[15] G.C. Marais, I.C. Stratton, A.J. Johnson, J. Hulcr, Progress in developing a bark beetle identification tool, PLoS One 20 (2025) e0310716. 10.1371/journal.pone.0310716.

[16] Z. Liu, J. Gao, G. Yang, H. Zhang, Y. He, Localization and classification of paddy field pests using a saliency map and deep convolutional neural network, Sci. Rep. 6 (2016) 20410. 10.1038/srep20410.

[17] S. Lim, S. Kim, S. Park, D. Kim, Development of application for forest insect classification using CNN, in: 2018 IEEE 15th International Conference on Control, Automation, Robotics and Vision (ICARCV), IEEE, 2018, pp. 1128–1131. 10.1109/ICARCV.2018.8581289.

[18] A.N. Alves, W.S. Souza, D.L. Borges, Cotton pests classification in field-based images using deep residual networks, Comput. Electron. Agric. 174 (2020) 105488. 10.1016/j.compag.2020.105488.

[19] T. Kasinathan, D. Singaraju, S.R. Uyyala, Insect classification and detection in field crops using modern machine learning techniques, Inf. Process. Agric. 8 (2021) 446–457. 10.1016/j.inpa.2020.09.006.

[20] Y. Liu, S. Liu, J. Xu, X. Kong, L. Xie, K. Chen, Y. Liao, B. Fan, K. Wang, Forest pest identification based on a new dataset and convolutional neural network model with enhancement strategy, Comput. Electron. Agric. 192 (2022) 106625. 10.1016/j.compag.2021.106625.

[21] V. Caruso, H. Shirali, C. Bouget, P. Cerretti, G. Curletti, M. de Groot, E. Groznik, J.M. Gutowski, C. Pylatiuk, R. Plewa, A. Roques, A. Sallé, J. Sweeney, K. Van Rooyen, L. Wührl, D. Rassati, Image-based recognition using advanced neural networks can aid surveillance of *Agrilus* jewel beetles, NeoBiota 105 (2026) 319–336. 10.3897/neobiota.105.180959.

[22] L. Wührl, L. Rettenberger, R. Meier, E. Hartop, J. Graf, C. Pylatiuk, Entomoscope: An open-source photomicroscope for biodiversity discovery, IEEE Access 12 (2024) 11785–11794. 10.1109/ACCESS.2024.3355272.

[23] H. Shirali, N.E. Böse, M. Kramer, J. Wang, N. Klug, R. Mikut, R. Meier, C. Pylatiuk, L. Wührl, Entomoscope 2.0 and ENIMAS 2.0: An open-source, AI-integrated platform for rapid and affordable insect digitization, PLoS One 21 (2026) e0351367. 10.1371/journal.pone.0351367.

[24] H. Shirali, L. Wührl, L. Lee, N. Klug, R. Meier, C. Pylatiuk, E. Hartop, Automated specimen triage for dark taxa: Deep learning enables orientation, sex identification and anatomical segmentation from robotic imaging, Syst. Entomol. 51 (2026) e70039. 10.1111/syen.70039.

[25] HeliconSoft Ltd., Helicon Focus 8 [software], 2023. https://www.heliconsoft.com/heliconsoft-products/helicon-focus/ (accessed 24 July 2026).

[26] T. Barnouin, F. Soldati, A. Roques, M. Faccoli, L.R. Kirkendall, R. Mouttet, J.-B. Daubrée, T. Noblecourt, Bark beetles and pinhole borers recently or newly introduced to France (Coleoptera: Curculionidae, Scolytinae and Platypodinae), Zootaxa 4877 (2020) 51–74. 10.11646/zootaxa.4877.1.2.

[27] M. Leza, L. Nuñez, J.M. Riba, C. Comparini, Á. Roca, D. Gallego, First record of the black twig borer, *Xylosandrus compactus* (Coleoptera: Curculionidae, Scolytinae) in Spain, Zootaxa 4767 (2020) 345–350. 10.11646/zootaxa.4767.2.9.

[28] J.M. Riba-Flinch, M. Leza, D. Gallego, First records of *Xylosandrus compactus* (Coleoptera: Curculionidae, Scolytinae) in the Iberian Peninsula: an expanding alien species?, Zootaxa 4970 (2021) 161–170. 10.11646/zootaxa.4970.1.8.

[29] M. Knížek, S.M. Smith, A new widely distributed invasive alien species of *Amasa* ambrosia beetles (Coleoptera: Curculionidae: Scolytinae: Xyleborini), Zootaxa 5403 (2024) 385–390. 10.11646/zootaxa.5403.3.8.

[30] S.M. Smith, J. Hulcr, Scolytus and other economically important bark and ambrosia beetles, in: F.E. Vega, R.W. Hofstetter (Eds.), Bark Beetles: Biology and Ecology of Native and Invasive Species, Academic Press, 2015, pp. 495–531. 10.1016/B978-0-12-417156-5.00012-5.

[31] [dataset] H. Shirali, N. Beyer, A. Battisti, M. Branco, T. Burzlaff, V. Caruso, M. Faccoli, J. Müller, D. Rassati, A. Roques, M. Reischl, P.H.W. Biedermann, C. Pylatiuk, Entomoscope image dataset and trained models for species and orientation classification of bark and ambrosia beetles (Scolytinae), Zenodo, version 1.0.0, 2026. 10.5281/zenodo.25530079.

[32] G. Jocher, J. Qiu, Ultralytics YOLO11, version 11.0.0 [software], 2024. https://github.com/ultralytics/ultralytics (accessed 24 July 2026).

[33] Finegrain, Finegrain Object Cutter [software], 2023. https://huggingface.co/spaces/finegrain/finegrain-object-cutter (accessed 24 July 2026).

[34] A. Dosovitskiy, L. Beyer, A. Kolesnikov, D. Weissenborn, X. Zhai, T. Unterthiner, M. Dehghani, M. Minderer, G. Heigold, S. Gelly, J. Uszkoreit, N. Houlsby, An image is worth 16x16 words: Transformers for image recognition at scale, in: International Conference on Learning Representations (ICLR), 2021. https://openreview.net/forum?id=YicbFdNTTy (accessed 24 July 2026).

[35] Z. Peng, L. Dong, H. Bao, Q. Ye, F. Wei, BEiT v2: Masked image modeling with vector-quantized visual tokenizers, arXiv:2208.06366 (2022), preprint. 10.48550/arXiv.2208.06366.

[36] Z. Liu, H. Mao, C.-Y. Wu, C. Feichtenhofer, T. Darrell, S. Xie, A ConvNet for the 2020s, in: Proceedings of the IEEE/CVF Conference on Computer Vision and Pattern Recognition (CVPR), 2022, pp. 11976–11986. 10.1109/CVPR52688.2022.01167.

[37] Y. Fang, Q. Sun, X. Wang, T. Huang, X. Wang, Y. Cao, EVA-02: A visual representation for neon genesis, Image Vis. Comput. 149 (2024) 105171. 10.1016/j.imavis.2024.105171.

[38] M. Tan, Q.V. Le, EfficientNetV2: Smaller models and faster training, in: Proceedings of the 38th International Conference on Machine Learning (ICML), PMLR 139, 2021, pp. 10096–10106.

[39] Leondgarse, Keras CV Attention Models [software], GitHub, 2022. 10.5281/zenodo.6506947.

[40] G. Jocher, A. Chaurasia, J. Qiu, Ultralytics YOLOv8, version 8.0.0 [software], 2023. https://github.com/ultralytics/ultralytics (accessed 24 July 2026).

[41] I. Loshchilov, F. Hutter, Decoupled weight decay regularization, in: International Conference on Learning Representations (ICLR), 2019. https://openreview.net/forum?id=Bkg6RiCqY7 (accessed 24 July 2026).

[42] T.-Y. Lin, P. Goyal, R. Girshick, K. He, P. Dollár, Focal loss for dense object detection, in: Proceedings of the IEEE International Conference on Computer Vision (ICCV), 2017, pp. 2980–2988. 10.1109/ICCV.2017.324.

[43] C. Szegedy, V. Vanhoucke, S. Ioffe, J. Shlens, Z. Wojna, Rethinking the inception architecture for computer vision, in: Proceedings of the IEEE Conference on Computer Vision and Pattern Recognition (CVPR), 2016, pp. 2818–2826. 10.1109/CVPR.2016.308.

[44] T. Akiba, S. Sano, T. Yanase, T. Ohta, M. Koyama, Optuna: A next-generation hyperparameter optimization framework, in: Proceedings of the 25th ACM SIGKDD International Conference on Knowledge Discovery and Data Mining, 2019, pp. 2623– 2631. 10.1145/3292500.3330701.

[45] S. Abnar, W. Zuidema, Quantifying attention flow in transformers, in: Proceedings of the 58th Annual Meeting of the Association for Computational Linguistics, Association for Computational Linguistics, 2020, pp. 4190–4197. 10.18653/v1/2020.acl-main.385.

[46] B. Zhou, A. Khosla, À. Lapedriza, A. Oliva, A. Torralba, Learning deep features for discriminative localization, in: Proceedings of the IEEE Conference on Computer Vision and Pattern Recognition (CVPR), 2016, pp. 2921–2929. 10.1109/CVPR.2016.319.

[47] D. Rassati, E. Petrucco Toffolo, A. Roques, A. Battisti, M. Faccoli, Trapping wood-boring beetles in Italian ports: a pilot study, J. Pest Sci. 87 (2014) 61–69. 10.1007/s10340-013-0499-5.

[48] D. Rassati, M. Faccoli, E. Petrucco Toffolo, A. Battisti, L. Marini, Improving the early detection of alien wood-boring beetles in ports and surrounding forests, J. Appl. Ecol. 52 (2015) 50–58. 10.1111/1365-2664.12347.

[49] H. Shirali, N. Beyer, barkbeetle-classifier, version 1.0.0 [software], GitLab, 2026. https://gitlab.kit.edu/kit/iai/ber/barkbeetle-classifier.

